# Limits of static multiplexed imaging in inferring how T cells infiltrate tumors from blood vessels

**DOI:** 10.64898/2026.12.05.771600

**Authors:** Y. Sungtaek Ju

**Affiliations:** Department of Mechanical and Aerospace Engineering and Department of Bioengineering University of California, Los Angeles, CA 90095

## Abstract

Highly multiplexed imaging can record the position and phenotype of every cell in a tumor section. The change in T-cell density with distance from blood vessels, as obtained through such imaging, may potentially help infer how T cells infiltrate tumors, for example through limited penetration from vessels, exclusion by hypoxia or transport through the tissue. A typical tissue section, however, captures a single time point, and it is unclear which of these mechanisms such data can distinguish. We examined this question in four publicly available imaging mass cytometry cohorts of breast carcinoma and vestibular schwannoma. We estimated T-cell density gradients within images, compared spatial models by how well they predicted cell positions in held-out patients, and tested the analysis procedures on synthetic data with a known answer. T-cell density declined on average with vessel distance in every cohort, but the decline varied widely between images and was reversed in some. In breast carcinoma, the decline mainly reflected tissue architecture: whether a T cell lay in stroma or in a tumor nest carried nearly all of the positional information, and vessel distance within stroma added no detectable information. Models of transport from vessels and static functions of distance predicted held-out cell positions equally well, so a single section cannot identify the mechanism. Three common analysis choices produced misleading results: vessel masks that included structures without endothelium, composition covariates that contained the cells being counted, and hypoxia zones that inherited the tissue composition of the cells defining them. After these were corrected, we found no evidence that T cells are excluded from hypoxia-marked regions beyond what tissue composition predicts. Static images thus show where T cells reside but these images may not show how they arrived. Inferring the mechanism will require time-resolved imaging or markers of perfusion and of T-cell entry sites.

## Introduction

The location of T cells in a tumor is as important as their number density. Exclusion of T cells from tumor nests is a recognized mechanism of resistance to immunotherapy (Joyce and Fearon 2015). In lung squamous carcinoma, a low ratio of CD8^+^ T cells in tumor islets to those in stroma predicts poor outcome (Peranzoni et al. 2018). In fresh slices of human carcinomas, dense extracellular matrix (Salmon et al. 2012) and prolonged contacts with macrophages (Peranzoni et al. 2018) retain T cells in the stroma. T-cell motility also differs between stroma and tumor islets, although reports disagree on the direction of the difference (Salmon et al. 2012; Bougherara et al. 2015).

Blood vessels are the sites at which T cells enter tissue and therefore provide a natural reference for their positions. T cells enter tissue preferentially through specific vessels. The density of high endothelial venules predicts T-cell infiltration in breast carcinoma (Martinet et al. 2011). In mouse models of melanoma in the brain, T cells leave the circulation almost exclusively through venous vessels at the tumor margin (Messmer et al. 2024). Moreover, tumor endothelium often expresses low levels of the adhesion molecules that T cells require to cross the vessel wall (Lanitis et al. 2025). Vessels also organize perivascular immune niches. CD8^+^ T cells co-localize with dendritic cells and macrophages along vessels in mouse tumors (Stoltzfus et al. 2021), and CCR7^+^ dendritic cells cluster at venous vessels in human carcinomas (Zitti et al. 2026). Finally, vessels supply oxygen. In mouse melanoma, cytotoxic T cells are less motile in avascular tumor areas (Manaster et al. 2019). Lymphocyte motility in tumors depends on local oxygen tension (Rytelewski et al. 2019), and continuous stimulation under hypoxia drives T-cell exhaustion (Scharping et al. 2021).

Highly multiplexed imaging now resolves the position and phenotype of every cell in tissue sections from hundreds of tumors (Jackson et al. 2020; Danenberg et al. 2022). A simple summary of such data is the change in T-cell density with distance from the nearest vessel. A decline is often interpreted as limited penetration from vessels, as hypoxia-driven exclusion or as evidence of how T cells migrate (e.g., Manaster et al. 2019; Nagy et al. 2025). However, a tissue section captures a single time point. Several features of the data complicate these interpretations. Vessels are identified by markers that record neither perfusion nor T-cell entry. Because vessels lie in stroma, vessel distance covaries with tissue composition. Profiles pooled across images combine differences between images with gradients within them. Finally, at steady state, different mechanisms can produce the same density profile.

Here we examine what static multiplexed images can and cannot reveal about how T cells infiltrate tumors from blood vessels, using four publicly available imaging mass cytometry cohorts: three of breast carcinoma (Jackson et al. 2020; Danenberg et al. 2022) and one of NF2-related vestibular schwannoma (Jones et al. 2025). We estimate gradients within images and evaluate models by their prediction of cell positions in held-out patients. We find that a within-image decline of approximately 5 per mm is reproducible across cohorts but depends on the vessel definition and varies widely between images. In breast carcinoma, most of the information on T-cell position lies in whether a T cell is located in stroma or in an epithelial nest. A commonly used adjustment for tissue composition can remove a true gradient. A single time point cannot distinguish transport of T cells from vessels from a static dependence of density on distance. Finally, a standard test of exclusion from hypoxic zones is biased by the cells that define the zones. Each problem and corresponding suggested check are summarized in Table 1.

**Table 1:**
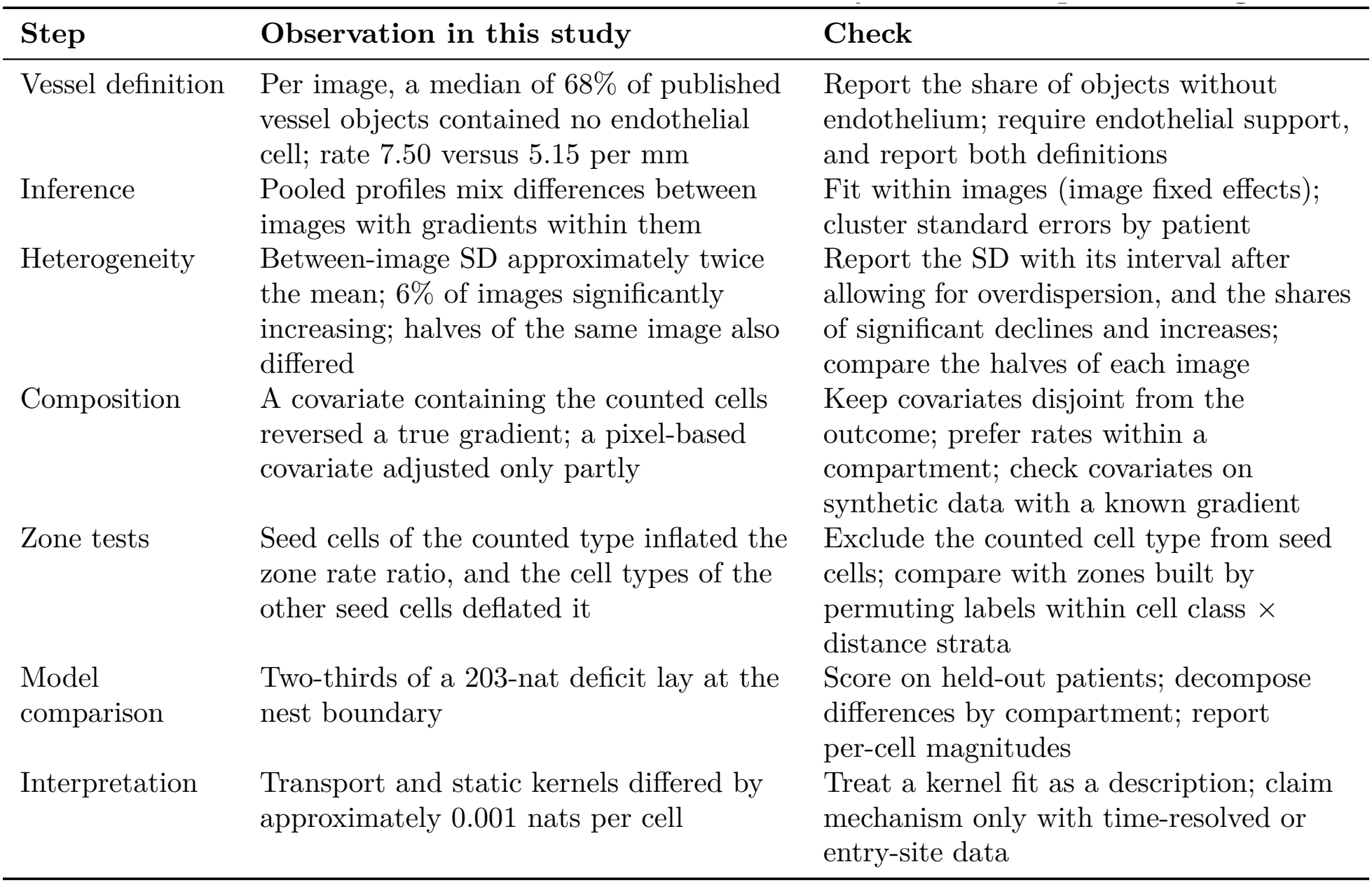
Checks for vessel-distance and zone analyses of multiplexed images.

| **Step** | **Observation in this study** | **Check** |
|---|---|---|
| Vessel definition | Per image, a median of 68% of published vessel objects contained no endothelial cell; rate 7.50 versus 5.15 per mm | Report the share of objects without endothelium; require endothelial support, and report both definitions |
| Inference | Pooled profiles mix differences between images with gradients within them | Fit within images (image fixed effects); cluster standard errors by patient |
| Heterogeneity | Between-image SD approximately twice the mean; 6% of images significantly increasing; halves of the same image also differed | Report the SD with its interval after allowing for overdispersion, and the shares of significant declines and increases; compare the halves of each image |
| Composition | A covariate containing the counted cells reversed a true gradient; a pixel-based covariate adjusted only partly | Keep covariates disjoint from the outcome; prefer rates within a compartment; check covariates on synthetic data with a known gradient |
| Zone tests | Seed cells of the counted type inflated the zone rate ratio, and the cell types of the other seed cells deflated it | Exclude the counted cell type from seed cells; compare with zones built by permuting labels within cell class × distance strata |
| Model comparison | Two-thirds of a 203-nat deficit lay at the nest boundary | Score on held-out patients; decompose differences by compartment; report per-cell magnitudes |
| Interpretation | Transport and static kernels differed by approximately 0.001 nats per cell | Treat a kernel fit as a description; claim mechanism only with time-resolved or entry-site data |

## Results

### T-cell density declines with vessel distance in four cohorts but varies widely between images

For each cohort, we estimated a within-image decay rate, defined as the slope of log T-cell density per mm of distance from the nearest vessel. Counts in distance bins were fitted by conditional Poisson regression with image fixed effects, so that each image serves as its own reference. Standard errors were clustered by patient (Methods). In METABRIC breast carcinoma, with vessels defined by the presence of endothelial cells (below), CD8^+^ T-cell density declined at 5.15 per mm [95% CI 3.98, 6.32] (decay length *≈* 194 µm; 738 images, 683 patients; Fig. 1a–e). Across 12 analysis variants, each changing a single analysis choice, the decay length ranged from 141 µm (fitting window 10–80 µm) to 221 µm (window 10–150 µm), that is, from 7.1 to 4.5 per mm (Supplementary Fig. S3). The decline was similar for pan-T cells in the Basel breast cohort, at 5.00 per mm [2.46, 7.54] (284 cores, 278 patients; 230 patients with T cells in the fitting window among cores with a published tumor mask). It was also similar for CD8^+^ T cells in NF2-related vestibular schwannoma, at 6.26 per mm [3.88, 8.65] (13 patients). Pan-T cells in the Zurich breast cohort declined at 5.45 per mm [1.30, 9.61] (267 cores, 71 patients). Within stroma alone, the two breast cohorts yielded similar rates: 2.97 per mm [1.95, 3.98] in METABRIC and 2.99 [0.55, 5.43] in Basel. However, stroma was defined differently in the two cohorts. In METABRIC, stroma was tissue outside the epithelial mask. In Basel, it was tissue outside the published tumor regions, which include intratumoral stroma.

**Figure 1:**
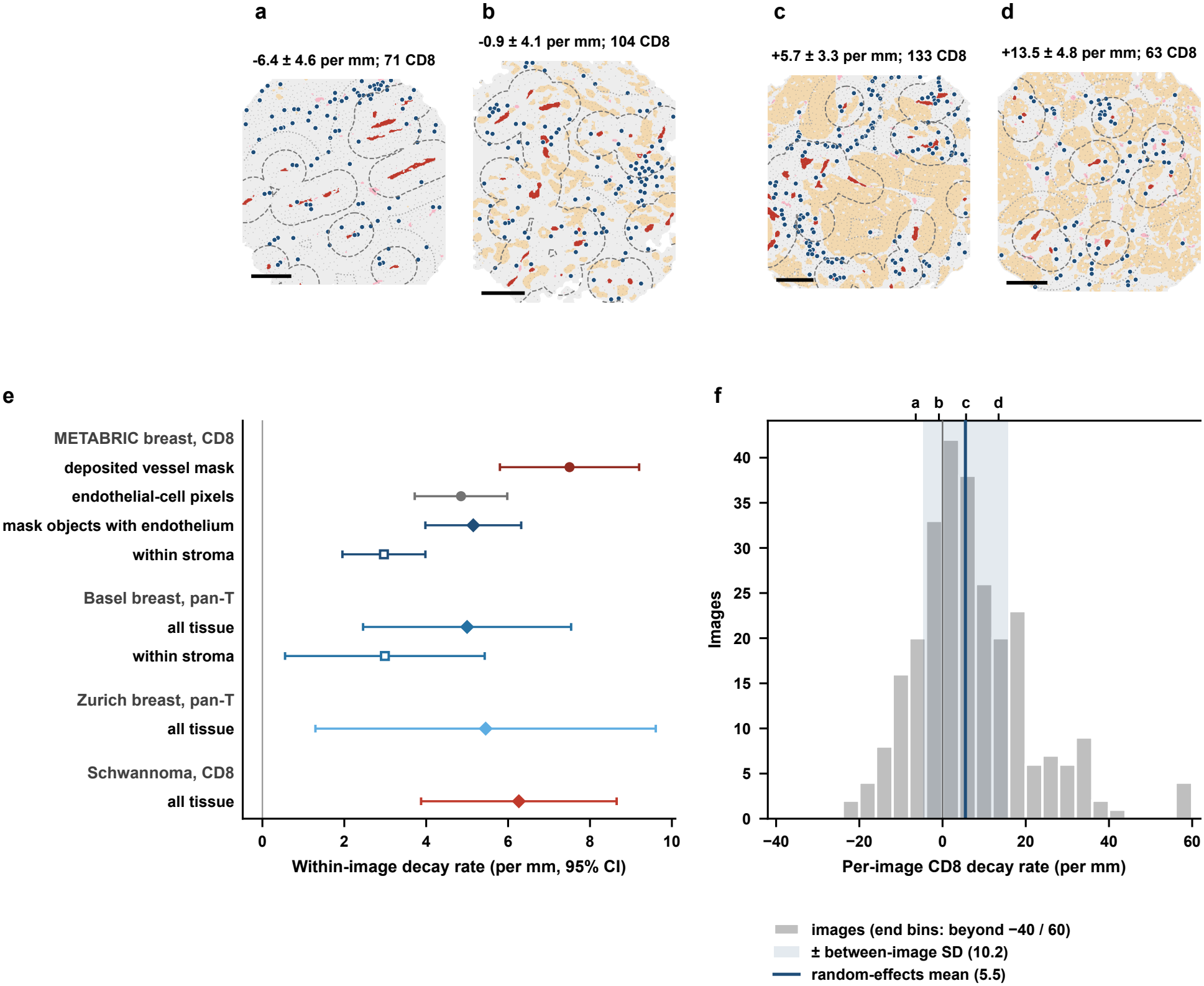
T-cell density declines with vessel distance within images but varies widely between them. **a–d**, Four METABRIC images, selected by a predefined rule before rendering: the images closest to the 10th, 25th, 50th and 75th percentiles of the per-image CD8^+^ decay rate among those with at least 40 CD8^+^ T cells in the fitting window and at least three vessel objects. Dark red, vessel-mask objects containing an endothelial cell; pink, vessel-mask objects without one; beige, epithelial mask; light gray, other tissue; blue dots, CD8^+^ T cells; small gray dots, other cells. Dashed and dotted contours mark 50 and 100 µm from the nearest endothelium-supported vessel. Panel titles give the per-image decay rate ± SE and the number of CD8^+^ T cells. Scale bars, 100 µm. **e**, Within-image decay rates (per mm; patient-clustered 95% CI): METABRIC CD8^+^ T cells under three vessel definitions and within stroma, Basel pan-T cells in all tissue and within stroma, Zurich pan-T cells and schwannoma CD8^+^ T cells. **f**, Per-image CD8^+^ decay rates for the 267 METABRIC images with at least 20 CD8^+^ T cells between 10 and 110 µm from a vessel. Line, Paule–Mandel random-effects mean; band, ± one between-image standard deviation; the images in a–d are marked on the top axis. The end bins collect rates below −40 and above 60 per mm.

#### The estimate depends on the vessel definition

The METABRIC data include a published vessel mask derived from CD31, smooth muscle actin (SMA) and caveolin-1 staining (Danenberg et al. 2022). Per image, segmented endothelial cells covered a median of only 32% of mask pixels, and a median of 68% of mask objects contained no endothelial cell. When every mask object was counted as a vessel, the CD8^+^ decay rate was 7.50 per mm [5.80, 9.20]. When vessels were defined by the pixels of segmented endothelial cells, it was 4.85 [3.72, 5.98]. When they were defined as mask objects containing at least one endothelial cell, it was 5.15 [3.98, 6.32]. On the same images and cells, the rate obtained with the published mask exceeded the rate obtained with endothelium-supported vessels by 2.35 per mm [1.08, 3.61], whereas the two endothelium-based definitions differed by 0.30 [−0.10, 0.71] (Fig. 1e). The vessel definition also affected a related result. Between 25 and 105 µm from vessels, resident fibroblasts declined almost as steeply as CD8^+^ T cells with endothelium-supported vessels (3.39 [2.66, 4.12] versus 3.87 [2.60, 5.15] per mm), but not with the published mask (2.28 versus 5.24). We therefore use mask objects containing at least one endothelial cell (endothelium-supported vessels) throughout. This definition may omit some true vessels, namely small or obliquely sectioned vessels whose endothelial cells were not segmented.

#### A pooled rate summarizes very different images

Among the 267 METABRIC images with at least 20 CD8^+^ T cells between 10 and 110 µm from a vessel, the 5th and 95th percentiles of per-image decay rates were −12.2 and 32.7 per mm (median 4.8; Fig. 1f). The between-image standard deviation was 10.2 per mm [8.9, 11.7] (Paule–Mandel), approximately twice the mean rate. This spread exceeds the sampling noise expected for independently placed cells. Within-image overdispersion was modest (Pearson dispersion 1.17), and a parametric bootstrap test rejected the hypothesis of a common rate across images (*p <* 0.002). Of the per-image estimates, 69% were positive, 31% indicated a significant decline and 6% a significant increase (*|z| >* 1.96). With the published mask, the spread was even larger (13.8 per mm [11.9, 16.0]). Rates also differed between the two contiguous halves of an image by more than sampling error. The two half-image rates correlated only weakly (Spearman 0.19 [0.06, 0.32]; 242 images). Of the variance in half-image rates not attributable to sampling error, a fraction of 0.34 [0.11, 0.56] was shared by the two halves of an image. These data therefore do not establish how the spread is partitioned between images and regions within them. The pooled gradient is thus a population average rather than a property shared by every tumor region.

### Most positional information lies in whether a T cell is in stroma or in an epithelial nest

To determine which features of tissue geometry predict the positions of CD8^+^ T cells, we scored models by the log-likelihood (in nats) of cell positions in held-out patients. We used five-fold cross-validation by patient, repeated five times, in METABRIC (598 patients, 29,076 CD8^+^ T cells; Methods). The best static model, expKD, multiplies an exponential of nearest-vessel distance by a nest factor that decays with depth into epithelial nests. Relative to a uniform density, it improved the held-out log-likelihood by 6,423 nats. This gain decomposes into three additive terms (Methods; Fig. 2a, b):

**Figure 2:**
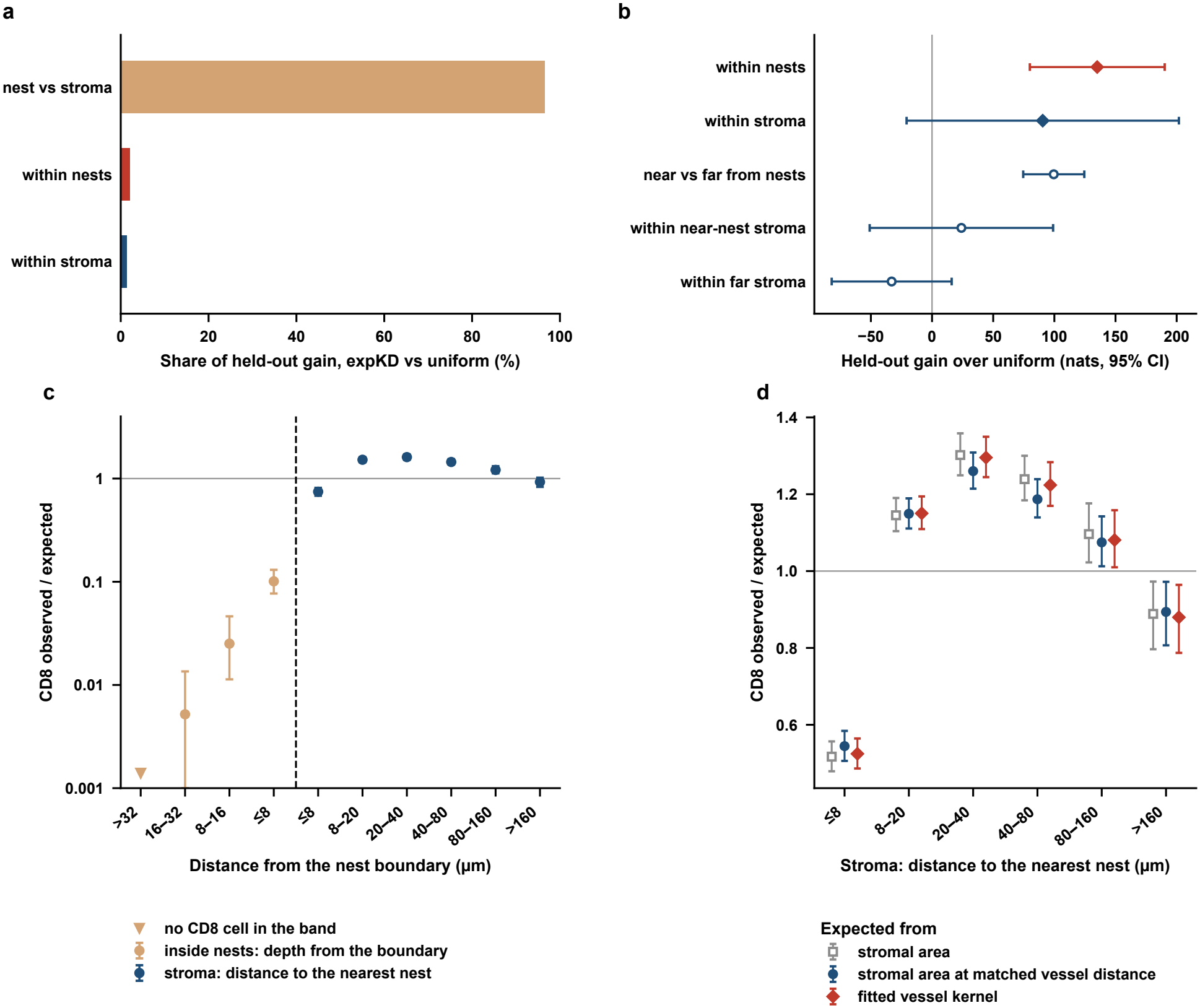
Most positional information lies in compartment membership. **a**, Held-out gain of expKD over a uniform density (METABRIC, five-fold patient cross-validation repeated five times, 598 patients), as shares due to nest-versus-stroma membership, shape within nests and shape within stroma. **b**, The terms other than membership (nats; corrected 95% CI). Open symbols split the stromal term into the division between stroma within 20 µm of a nest and the rest, and the shape within each. **c**, CD8^+^ T cells observed / expected from area within the same image, by signed distance to the nest boundary: depth into nests left of the dashed line, distance into stroma right of it (log scale; patient-bootstrap 95% CI). Triangles at the bottom mark bands with no CD8^+^ T cell. **d**, Stroma only: observed / expected by distance to the nearest nest, with the expectation from stromal area, from stromal area at matched vessel distance, or from the fitted vessel kernel.

| Term | Held-out gain over uniform (nats) | Share |
|---|---|---|
| Nest-versus-stroma membership | 6,198 | 96.5% |
| Shape within nests | 135 | 2.1% |
| Shape within stroma (vessel distance) | 91 [−21, 202] | 1.4% |

The compartment occupied by a T cell therefore carries almost all of the predictive information. Vessel distance within stroma carries a small share, and its confidence interval includes zero. Because vessels lie in stroma, part of any vessel-distance gradient reflects the location of stroma.

#### T cells rarely penetrate beyond the nest boundary

Per unit area, CD8^+^ density inside nests was 6.1% [4.6, 8.0] of that in the stroma of the same image. Of the CD8^+^ T cells inside nests, 92% lay within 8 µm of the boundary (469 of 508; 639 images; Fig. 2c). The fitted attenuation length into nests was approximately 5 µm on the 4-µm grid and approximately 3 µm on the 2- and 1-µm grids (Supplementary Fig. S2). Both values are comparable to a lymphocyte radius. Within the precision of mask alignment, CD8^+^ T cells inside nests therefore lie at the boundary. Adding this depth term improved held-out prediction by 126 nats [51, 202] (expKD versus expK, which has a constant nest factor). Almost all of the improvement lay in the term for shape within nests (Fig. 2b).

#### Within stroma, density varies with distance to nests

We compared observed CD8^+^ counts in bands of stroma at increasing distance from the nearest nest with the counts expected from stromal area at the same vessel distance in the same image (Fig. 2d). Stroma within 8 µm of a nest contained approximately half the expected count (observed/expected 0.54 [0.51, 0.58]; 639 images, 598 patients). Stroma 8–80 µm from a nest was enriched (1.15–1.26), and stroma more than 160 µm from any nest was depleted (0.89 [0.81, 0.97]). Stroma within 20 µm of a nest is located farther from vessels than the remaining stroma (mean 70 versus 54 µm). Expectations based on stromal area alone, ignoring vessel distance, differed by no more than 0.06 in any band, so this profile does not arise from vessel distance. The first band spans one to two pixels of the 4-µm analysis grid, approximately one cell diameter. The depletion in this band may therefore reflect imprecise mask placement or space occupied by epithelial cells rather than T-cell behavior. We therefore present the profile in Fig. 2d as a description of where stromal T cells lie and do not interpret it mechanistically.

### Adjustment for a composition covariate that contains the counted cells can remove a true gradient

If epithelium is more abundant far from vessels, a T-cell gradient could simply reflect tissue composition. The usual adjustment includes local epithelial content as a covariate. How this content is measured strongly affects the result. We first demonstrate this on synthetic cohorts with a known gradient (20 cohorts of 300 images; Fig. 3a; Methods). In each cohort, CD8^+^ density per unit stromal area declined at 2 per mm, the stromal fraction decreased away from vessels, and CD8^+^ T cells constituted approximately 4% of cells. Per tissue area, the unadjusted rate was therefore 9.1 per mm. Within stroma, it was 2.2 per mm, and 95% of its confidence intervals contained the true value. Adding the epithelial share of all cells, which includes the counted CD8^+^ T cells, reversed the within-stroma estimate to −5.3 per mm. No interval contained the true value. Because T cells are among the cells counted, a bin with more T cells has a lower epithelial share, so the covariate partly encodes the outcome. Per tissue area, the epithelial share of non-immune cells barely changed the estimate (8.8 per mm). The epithelial-mask area share adjusted it only partially and inconsistently (mean 4.5 per mm; −0.1 to 7.6 across cohorts). A linear covariate therefore does not reliably remove a compositional gradient, and the within-stroma rate is the more interpretable quantity.

**Figure 3:**
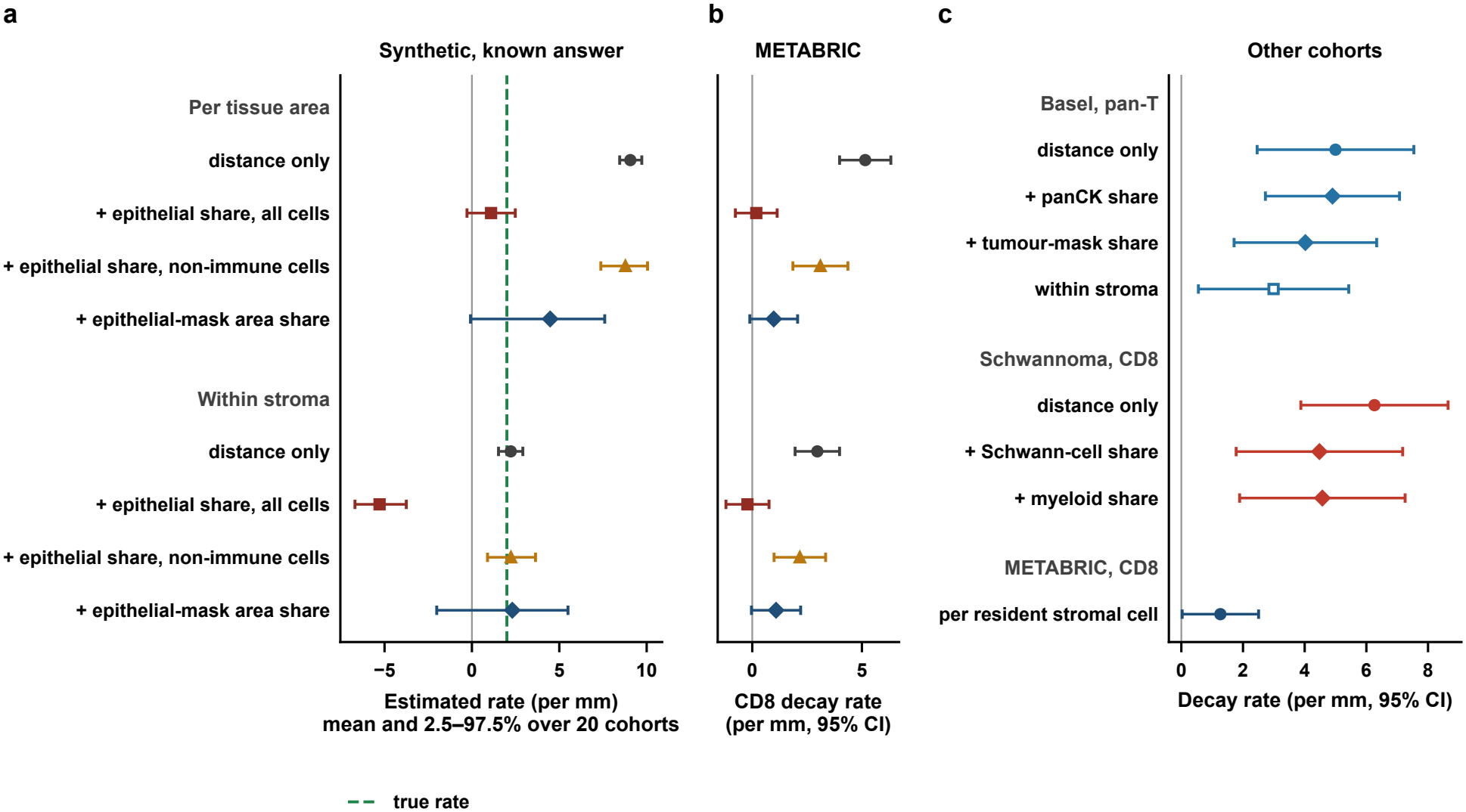
Adjustment for a composition covariate that contains the counted cells can remove a true gradient. **a**, Synthetic cohorts in which CD8^+^ density per unit of stromal area declines at 2 per mm (dashed line): mean estimate and 2.5–97.5% range over 20 cohorts of 300 images, per tissue area and within stroma, for distance alone and with each covariate. **b**, METABRIC CD8^+^ T cells, the same models (rows as in a; patient-clustered 95% CI). **c**, The controls available in the Basel and schwannoma cohorts, and METABRIC CD8^+^ T cells per resident stromal cell (joint model).

In METABRIC, the three covariates yielded three different estimates (Fig. 3b):

| CD8<sup>+</sup> decay rate, per mm [95% CI] | All tissue | Within stroma |
|---|---|---|
| Distance only | 5.15 [3.98, 6.32] | 2.97 [1.95, 3.98] |
| + epithelial share of all cells | 0.18 [−0.77, 1.14] | −0.22 [−1.20, 0.77] |
| + epithelial share of non-immune cells | 3.11 [1.85, 4.36] | 2.17 [1.00, 3.35] |
| + epithelial-mask area share | 0.98 [−0.11, 2.07] | 1.09 [−0.04, 2.21] |

With the epithelial-mask area share, a pixel-based covariate, the all-tissue rate fell by approximately 80%, to 0.98 per mm. In light of the synthetic results, this indicates that most of the all-tissue gradient reflects composition. The adjusted value is not a reliable estimate of the residual gradient. As in the synthetic data, the epithelial share of all cells reduced the within-stroma rate to below zero. Within stroma, where composition enters only through area, the rate was 2.97 per mm [1.95, 3.98], close to the Basel estimate of 2.99 [0.55, 5.43]. The epithelial mask incompletely covers nests, so some epithelium is classified as stroma. When nests were defined as the mask plus a 5-µm margin around every epithelial cell, the within-stroma rate was 2.68 per mm [1.68, 3.68]. The held-out analysis in the previous section indicates where the information in this stromal gradient lies. Vessel distance predicts how stromal T cells are distributed between stroma near nests and stroma far from them, but adds no detectable information within either region. These data therefore cannot determine whether the stromal gradient reflects proximity to vessels or the arrangement of stroma around nests. Resident stromal cells also declined, at 3.90 per mm [3.29, 4.52] within images. In a joint model, CD8^+^ density per resident stromal cell therefore declined at only 1.27 per mm [0.03, 2.51], versus 5.15 per mm for CD8^+^ density per unit area.

The compositional explanation could not be tested in the same way in the other cohorts. In Basel, the gradient remained 4.90 per mm [2.73, 7.08] after adjustment for the local panCK^+^ share and 4.02 [1.71, 6.33] after adjustment for the published tumor-mask share. These masks outline whole tumor regions, including intratumoral stroma, so they do not correspond to the METABRIC covariate. In schwannoma, the gradient remained 4.48 per mm [1.78, 7.18] after adjustment for the Schwann-cell share. Both cohorts retain gradients larger than the METABRIC residual, but neither has a pixel-based covariate equivalent to the METABRIC epithelial mask. Whether this reflects a difference between tissues or between covariates remains unresolved.

### A single tissue section does not distinguish transport from a static dependence on distance

A decline with vessel distance is often interpreted as evidence that T cells enter at vessels and spread through tissue. We tested whether held-out positions favor a transport model over a static function of distance. The transport models solve a diffusion equation with first-order removal (a screened diffusion equation) from every vessel boundary through the tissue, so that cells reach each point along paths around obstacles rather than along a straight line (Methods). T1D combines this field with the same nest factor as expKD, so the two models differ only in their stromal density function (kernel).

In held-out patients, T1D scored 38.0 nats lower than expKD [−83, +7] over 29,076 cells, approximately 0.001 nats per cell (Fig. 4d). The stromal term accounted for −34.5 [−79, +10]. In these tissues, the two kernels perform almost equally on held-out cells, so cell positions in a single section provide almost no information to discriminate between them. The fitted densities themselves differ only slightly. In the median held-out image, the two kernels place 1.5% of the probability mass within stroma differently (10th–90th percentile across images 1.0–2.1%; Fig. 4c). In the example image, the 2nd–98th percentile range of stromal density, pooled over both kernels, spans only approximately 0.93–1.05 times the stromal mean. The transport density is flatter (Fig. 4a, b). Once nest membership is modeled, both kernels vary only weakly across an image. The static kernel’s decay length is 547 µm, and the transport penetration length is 376 µm. This result reflects a limit on what these data can identify, not evidence against transport.

**Figure 4:**
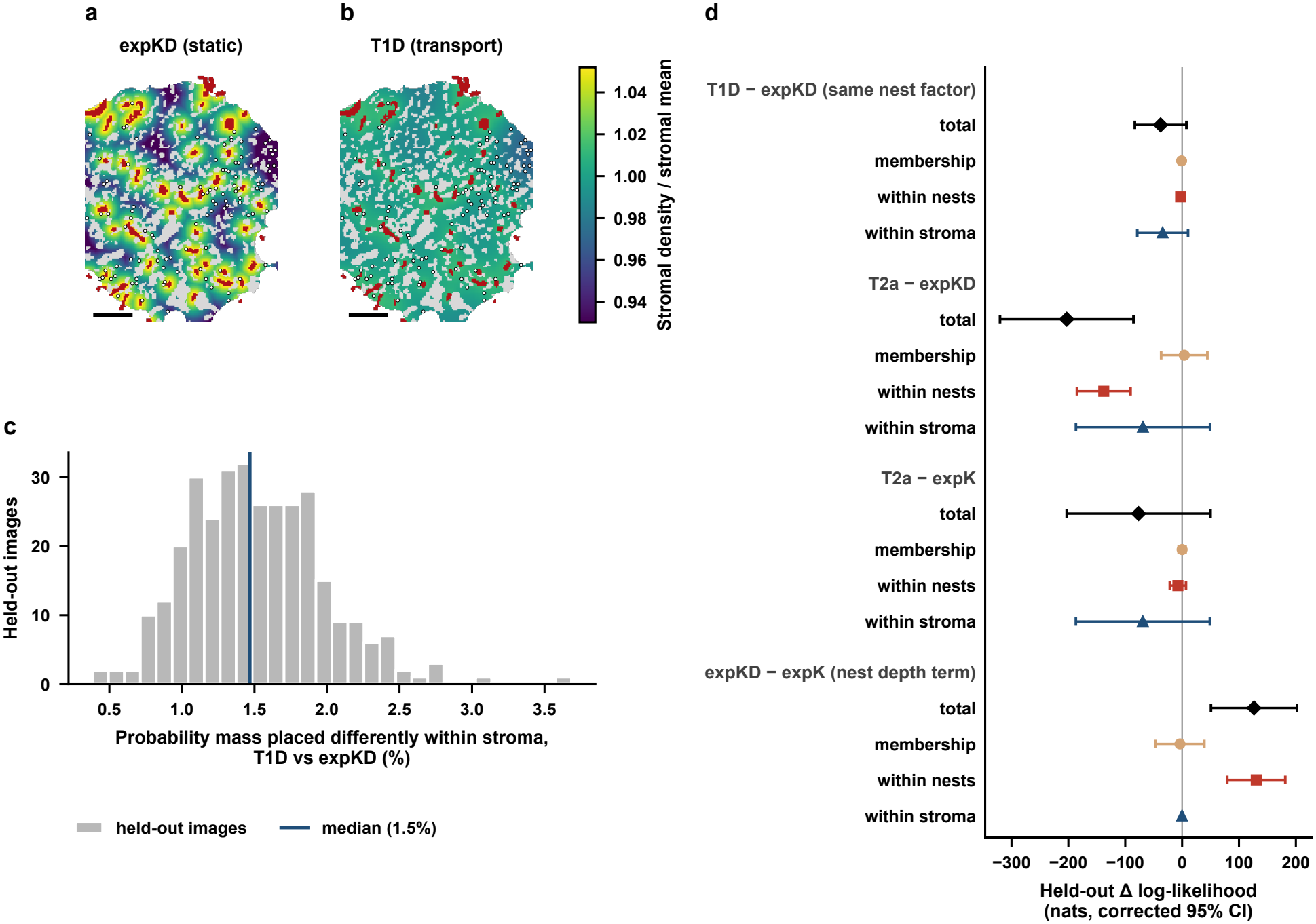
A single tissue section does not distinguish transport from a static dependence on distance. **a, b**, A held-out image selected by a predefined rule (the image whose CD8^+^ count is closest to the median among images with at least 50 CD8^+^ T cells): densities of expKD (a) and T1D (b), fitted on the other half of patients, within stroma and divided by their stromal mean. The color range is the 2nd–98th percentile of both. Gray, nests; red, vessels; white dots, CD8^+^ T cells. Scale bars, 100 µm. **c**, Share of probability mass that the two kernels place differently within stroma (total-variation distance) across the 325 held-out images of one 50/50 patient split; line, median. **d**, Held-out log-likelihood differences (five-fold patient cross-validation repeated five times; nats, corrected 95% CI), split into membership, shape within nests and shape within stroma.

A second transport model, T2a, allows T cells to migrate more slowly in nests, so that its field decays more rapidly there. It scored 202.9 nats below expKD [−320, −86]. The compartment decomposition locates the deficit. Two-thirds of it, −137.8 nats [−185, −91], lay in the shape within nests. In T2a, the decay into nests is tied to the stromal parameters. Along its likelihood profile, the attenuation length never fell below 11 µm, whereas expKD yields approximately 5 µm. T2a was indistinguishable from expK, which has no depth term (−76.5 [−203, +50]). Its likelihood surface also had two distinct optima in the training patients, 23.6 nats apart, but both predicted held-out positions equally well (+0.4 [−2.9, +3.7]). The apparent failure of T2a therefore reflects the parametrization of its nest boundary rather than its description of stroma. Scoring models by total likelihood alone would have obscured this distinction.

### Tests of T-cell exclusion around CAIX^+^ cells are confounded by the cells that define the zones

Hypoxia is widely considered to exclude T cells. Three cohorts included carbonic anhydrase IX (CAIX), an endogenous hypoxia marker: Basel and Zurich (pan-T cells) and schwannoma (CD8^+^ T cells). As expected for a hypoxia marker, the fraction of CAIX^+^ cells increased with vessel distance in all three cohorts (Fig. 5a). The increase was modest in Basel and approximately threefold between 5 and 105 µm in Zurich. In schwannoma, the fraction increased within the first 35 µm and then reached a plateau. A simple test defines zones as tissue within 15 µm of CAIX^+^ cells (seed cells) and compares T-cell density inside and outside the zones at matched vessel distance. This comparison is subject to two biases. Correcting the first reveals the second (Fig. 5).

**Figure 5:**
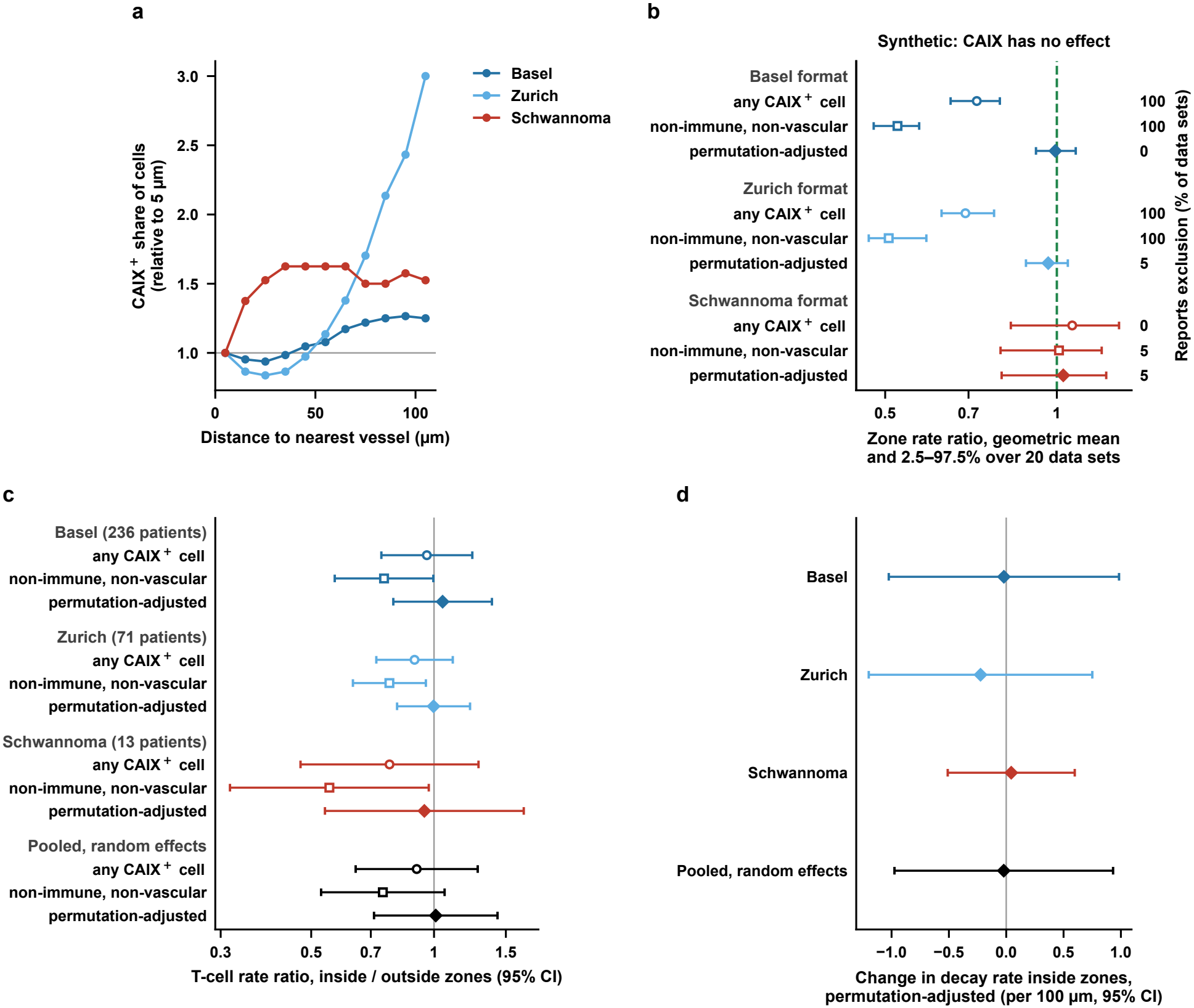
Tests of T-cell exclusion around CAIX^+^ cells are confounded by the cells that define the zones. **a**, Positive control: share of cells that are CAIX^+^ by vessel distance, relative to the share at 5 µm. **b**, Synthetic data sets in which CAIX has no effect on T cells (breast format: T cells four times sparser in nests; schwannoma format: no difference between compartments): geometric-mean zone rate ratio and 2.5–97.5% range over 20 data sets for each seeding design (seeds of any CAIX^+^ cell, seeds of non-immune, non-vascular CAIX^+^ cells, and the permutation-adjusted design). Right axis, the share of data sets whose 95% interval lies below 1. **c**, The same three designs in the real cohorts (patient-clustered 95% CI) and random-effects pools for each design. **d**, Change in the decay rate inside zones after permutation adjustment (per 100 µm), per cohort and pooled.

The first bias arises when CAIX^+^ T cells themselves are allowed to serve as seed cells (self-seeding): every such T cell then lies inside a zone by construction. CAIX^+^ cells constituted 2.9%, 2.7% and 0.8% of counted T cells in Basel, schwannoma and Zurich, respectively. This inflates the zone rate ratio by an estimated factor of 1.19, 1.18 and 1.08 (Methods). Restricting seed cells to non-immune, non-vascular CAIX^+^ cells removed this bias. This design, however, indicated exclusion in every cohort, with rate ratios of 0.75 [0.57, 0.996], 0.55 [0.32, 0.97] and 0.78 [0.63, 0.96].

The second bias arises from the cell types of the seed cells. Non-immune, non-vascular cells are predominantly tumor cells in breast carcinoma and Schwann cells in schwannoma. The zones therefore lie in tissue where T cells are sparse irrespective of oxygen. In synthetic cohorts in which CAIX had no effect on T cells but T cells were four times sparser in nests, this design yielded rate ratios of 0.53 and 0.51 (geometric means over 20 synthetic data sets). It indicated exclusion in every data set. We therefore constructed comparison zones by permuting CAIX labels among eligible cells within strata of cell class *×* 10-µm vessel-distance bin. The observed rate ratio was then divided by the geometric mean of the permuted rate ratios (Methods). On the same synthetic data, the permutation design yielded 0.99 and 0.97. It indicated exclusion in 0 and 1 of 20 data sets, consistent with the rate expected by chance (Fig. 5b). In synthetic data sets in the schwannoma format, in which T-cell density did not differ between tissue compartments, all three designs yielded rate ratios close to 1 (1.01–1.06).

In the real data, CAIX^−^ zones of the same cell classes at the same vessel distances reproduced the observed deficits (geometric-mean permuted rate ratios 0.72, 0.59 and 0.78):

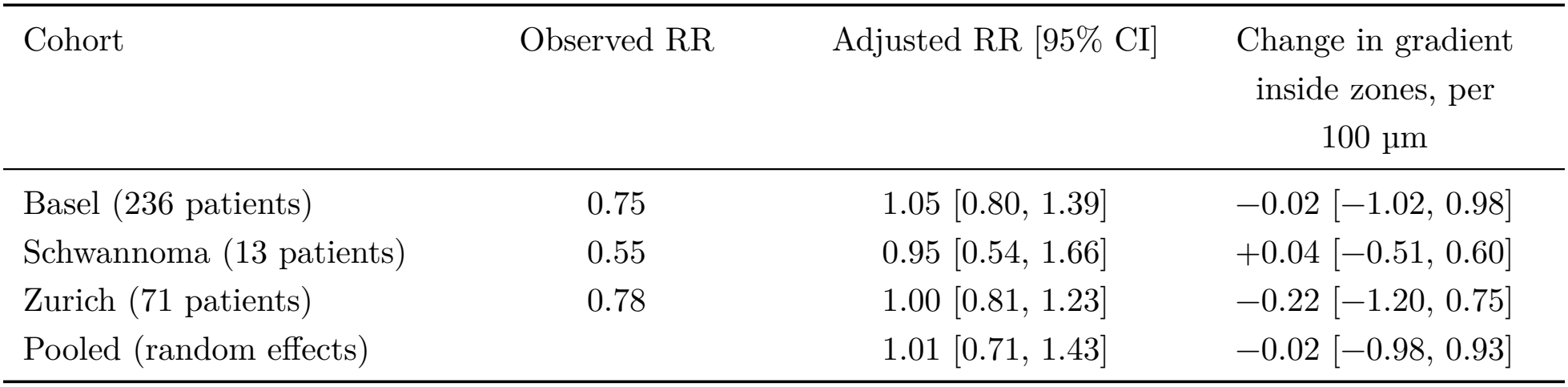

No cohort showed T-cell exclusion or a steeper gradient inside CAIX zones beyond that predicted by composition. The pooled random-effects interval cannot rule out an exclusion of up to 29%. The fixed-effect interval (0.86–1.18) would rule out an exclusion of 14% or more. As in METABRIC, cell-count composition covariates provided incomplete adjustment. The pixel-based tumor-mask share agreed with the permutation design in Basel and Zurich (adjusted rate ratios 0.93 and 0.94). In schwannoma, which lacks a pixel-based covariate, adjustment for the Schwann-cell share alone would have suggested exclusion (0.58 [0.35, 0.96]). Permuted zones covered 10–14% more tissue than real zones in breast carcinoma and 31% more in schwannoma. The comparison is therefore less closely matched in schwannoma.

## Discussion

Across four cohorts and two tumor types, T-cell density within images declines with distance from endothelium-supported vessels at approximately 5 per mm. This estimate is robust, but it represents a population average. The underlying images differ widely, as do regions within them, and in some images density increases away from vessels. In breast carcinoma, the gradient is largely explained by tissue compartments. Whether a T cell is located in stroma or in an epithelial nest accounts for 96.5% of the best static model’s held-out gain over a uniform density, and CD8^+^ T cells are almost absent from nests. Vessel distance within stroma adds little detectable information. In this view, a vessel-distance gradient in a single section primarily reflects the location of stroma.

The gradient cannot, however, reveal mechanism. A transport model, in which T cells enter at vessels and spread through tissue, and a static exponential function of nearest-vessel distance scored within approximately 0.001 nats per cell of each other in held-out patients. In the median image, they placed only 1.5% of the stromal probability mass differently. At steady state, transport with region-specific motility and chemotaxis along a diffusing, decaying vessel-derived cue can produce the same density profile. A likelihood based on positions therefore compares kernels rather than mechanisms. Our results further show that, once compartments are modeled, even the kernels are barely distinguishable in these tissues. Identifying how T cells reach tissue will require data that resolve time or entry sites, such as serial or intravital imaging, or markers of the venous vessels through which T cells enter (Messmer et al. 2024). Methods that infer tissue dynamics from a single snapshot would likewise rely on a (quasi-)steady-state assumption if applied to these cohorts (Somer et al. 2026).

The hypoxia result is negative, with a bounded effect size. Zones around CAIX^+^ cells contained as many T cells as comparison zones constructed from the same cell classes at the same vessel distances. The data cannot rule out a modest exclusion of up to 29% (random-effects interval). Moreover, CAIX reflects cumulative rather than current hypoxia. It persists after reoxygenation (Turner et al. 2002; Russell et al. 2009) and agrees only partially with pimonidazole staining (Rademakers et al. 2011). In human carcinomas, CAIX is expressed approximately 80–90 µm from vessels (Beasley et al. 2001; Swinson et al. 2003). The test therefore addresses static exclusion by chronically hypoxic tissue, not an effect of oxygen on T-cell motility.

Oxygen nevertheless remains the relevant metabolic variable at these distances. In a Krogh tissue-cylinder model (Krogh 1919) with Michaelis–Menten consumption, oxygen falls to approximately 0.13 of its vascular value at a cord radius of 105 µm. Cord-averaged glucose, by contrast, remains at 0.93–0.98 of its vascular value over the interquartile range of supply ratios estimated from paired measurements in tumor xenografts (Kallinowski et al. 1989). Glucose decreases further only if its diffusivity is set to the lower-bound value measured in packed tumor cells (Busemeyer et al. 1977). It then averages 0.64–0.87 over the same range of supply ratios and 0.38–0.90 over the full range (Supplementary Fig. S1; Supplementary Methods). T cells far from vessels would therefore encounter hypoxia before glucose deprivation. An oxygen field computed from vessel masks is, however, a poor proxy for that hypoxia. In one breast carcinoma imaged in three dimensions by imaging mass cytometry (Kuett et al. 2022), in-plane distances from T cells to the nearest vessel were approximately twice the three-dimensional distances. Moreover, vessel masks contain no information on perfusion.

Four of the problems encountered here are likely to recur whenever cell positions are related to vessels or to marker-defined cell states. Each problem and corresponding suggested check are provided in Table 1. The vessel definition changed the main estimate of the decay rate by 46%, because objects without endothelium lie in stroma, where T cells reside. A composition covariate that contains the counted cells reversed a true within-stroma gradient in synthetic data. Zones defined around marker-positive cells inherited the tissue composition of those cells. They indicated exclusion in every synthetic data set in which T cells were sparser in nests, although CAIX had no effect. Finally, a model comparison based on total likelihood alone would have attributed to the stromal kernel a deficit that arose at the nest boundary.

This study has limitations. All distances were measured in-plane. Vessels were defined by markers, so every endothelium-supported vessel was treated as a source, regardless of whether it was perfused or admitted T cells. Nests were defined differently in each cohort, so the compositional explanation could be tested fully only in METABRIC. In Basel and schwannoma, gradients of 4–5 per mm remain after the available controls, and these data cannot determine whether this difference reflects tissue biology or the covariates. Within breast stroma, a gradient of approximately 3 per mm remains. Held-out prediction, however, attributes its information to the partition of stroma into regions near and far from nests. The stroma adjacent to nests, which is depleted of T cells within 8 µm and lies farther from vessels within 20 µm, may contribute to this gradient, but this was not tested. Finally, there was no independent validation cohort for the METABRIC analyses, so we have emphasized results that are consistent across cohorts, analysis variants and synthetic checks. The main open question concerns heterogeneity. Some images show steep declines from vessels, whereas others show no decline or the reverse. None of the variables analyzed here explains this variation. A natural next step is to relate gradients, between and within images, to immune phenotype, tumor subtype and outcome, in a design specified before the data are examined.

## Methods

### Cohorts

#### METABRIC breast carcinoma

Imaging mass cytometry of 746 tumor images from 690 patients (Danenberg et al. 2022; Zenodo 10.5281/zenodo.5850952) provided single-cell phenotypes and cell, vessel and epithelial masks at 1-µm resolution. Only tumor images were used. Cells flagged as imaging artifacts (hot-pixel aggregates) were excluded. The corrected cell masks (Zenodo 10.5281/zenodo.15615709) replaced the pre-processing masks in the original release. The vessel and epithelial masks are identical in both releases. The image stacks (Zenodo 10.5281/zenodo.6036188) were used to define tissue.

#### Basel and Zurich breast carcinoma

Two cohorts of Jackson et al. (2020) (Zenodo 10.5281/zenodo.3518284) were analyzed with a single pipeline: tumor cores from Basel (284 cores, 278 patients; cores annotated as non-tumor excluded) and primary-tumor cores from the tumor center and periphery in the Zurich multicore cohort (267 cores, 71 patients). Single-cell mean intensities were transformed as log(1 + x) and thresholded per cohort by Otsu’s method (Otsu 1979) for pan-cytokeratin, von Willebrand factor (vWF), CD45, CD3 and CAIX. T cells were CD3^+^CD45^+^ cells, and endothelial cells were vWF^+^ non-T cells.

#### NF2-related vestibular schwannoma

Imaging mass cytometry of treatment-naive tumors (Jones et al. 2025; Dryad 10.5061/dryad.wwpzgmstv) provided cell coordinates, normalized intensities, population labels and masks for 72 regions from 13 patients. CD8^+^ T cells comprised the two populations of CD8^+^ terminally differentiated effector memory T cells (TEMRA) defined by the authors, and vessels comprised endothelial cells and pericytes. CAIX^+^ cells had normalized CAIX intensity above 0.30, a threshold set above a plateau of discretized intensity values in that channel. *Three-dimensional imaging mass cytometry.* The three-dimensional reconstruction of a HER2^+^ breast carcinoma by Kuett et al. (2022) (Zenodo 10.5281/zenodo.4752030; 152 sections at 2-µm spacing) was used to compare in-plane with three-dimensional distances.

### Vessel and tissue definitions

In METABRIC, three vessel definitions were compared on the same 738 images from 683 patients: (i) the published vessel mask, (ii) pixels of segmented endothelial cells and (iii) published mask objects containing at least one pixel of a segmented endothelial cell. The last is used throughout unless stated otherwise. Differences between definitions were estimated by fitting all three jointly, with image *×* definition strata and standard errors clustered by patient across definitions. The interval thus accounts for the shared images and cells. In the other cohorts, vessels were defined by endothelial cells (and pericytes in schwannoma).

In METABRIC, tissue was the union of two sets: segmented cells after morphological closing with an 8-µm disk, and pixels whose smoothed signal (sum over channels of asinh-transformed counts, Gaussian *σ* = 4 µm) exceeded a threshold. The threshold was set a quarter of the way from the background (glass) level to the level at cell centers. Holes were filled, and fragments smaller than 2,000 µm^2^ were removed. This procedure was selected, before any model was fitted, on the basis of how well it enclosed segmented cells. In the other cohorts, tissue was defined as segmented cells after closing with an 8-µm disk. In METABRIC, nests were defined by the published epithelial mask. For likelihood fits, the domain was restricted to connected tissue regions containing at least one vessel, because a steady-state source model assigns zero density to a region without a source. A 24-µm band at the tissue edge was also excluded.

### Within-image decay rates

For each image, the Euclidean distance transform from vessel pixels gave the distance of every tissue pixel and cell centroid to the nearest vessel. Cell counts *n_ij_* and tissue area *a_ij_* (excluding vessel pixels) were tabulated in 10-µm bins *j* for each image *i*. Fits used bins centered between 15 and 105 µm. The model

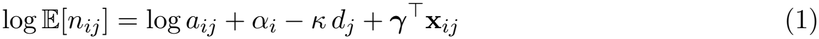

was fitted conditional on each image’s total count. This eliminates the image intercepts *α_i_* and leaves a multinomial likelihood with bin probabilities proportional to *a_ij_* exp(*−κd_j_* + ***γ***^T^**x***_ij_*). The decay rate is *κ* (reported per mm), and the decay length is 1*/κ*. For within-stroma fits, *a_ij_* was stromal area. Robustness variants changed one choice at a time: bin width (5 or 20 µm), fitting window (10–80 or 10–150 µm), closing radius of 4 or 16 µm for cell-based tissue, minimum vessel object size (20 or 50 pixels), minimum number of CD8^+^ T cells per image (10 or 30), exclusion of a 24-µm edge band, and patient instead of image fixed effects.

#### Composition covariates

Three covariates **x***_ij_* were compared, each computed per image and distance bin: (i) the epithelial share of all cells (which includes the CD8^+^ T cells being counted), (ii) the epithelial share of non-immune cells and (iii) the share of tissue area covered by the epithelial mask. Rows were all image–distance-bin combinations containing at least one cell. In Basel, the covariates were the local panCK^+^ share of cells and the share of tissue covered by the published tumor masks. In schwannoma, the covariate was the Schwann-cell share of cells.

#### CD8^+^ T cells per resident stromal cell

Counts of CD8^+^ T cells and of resident stromal cells (the fibroblast, FSP1^+^ fibroblast, myofibroblast and PDPN^+^ myofibroblast phenotypes of Danenberg et al. 2022) were fitted jointly, with image *×* cell-type fixed effects, an area offset and a distance slope for each type. The rate per stromal cell is the difference between the two slopes. We did not use the stromal-cell count as an offset, that is, as the denominator of the CD8^+^ rate. In bins with few stromal cells, the count is often zero, and such bins would be discarded. In the remaining bins, the random variation of a small count would enter the denominator directly. Both effects would bias the estimated slope.

### Inference

Standard errors were clustered by patient with a *G/*(*G −* 1) correction, where *G* is the number of contributing patients. Intervals used normal quantiles in METABRIC (*G ≈* 600) and *t*(*G −* 1) quantiles in the Basel, Zurich and schwannoma cohorts.

### Between-image heterogeneity

For each METABRIC image with at least 20 CD8^+^ T cells between 10 and 110 µm from a vessel and at least four bins with tissue, the decay rate was estimated by conditional Poisson maximum likelihood (Newton iteration from zero; all 267 fits converged). Overdispersion of bin counts within images was estimated by the Pearson statistic summed over images, divided by its degrees of freedom (*ϕ*). Per-image standard errors were multiplied by 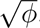. The between-image standard deviation *τ* was estimated by Paule and Mandel’s method (Paule and Mandel 1982) with a Q-profile interval (Viechtbauer 2007), which is constructed for this estimator. The DerSimonian–Laird estimate (DerSimonian and Laird 1986) was 8.0 per mm. Homogeneity was tested by a parametric bootstrap. Counts were redrawn 500 times (seed 2028) as negative binomial with variance *ϕ ×* mean around a common rate (*τ* = 0), and the full estimator was rerun on each draw. Recovery of *τ* was checked with 200 draws at the estimated value. Because per-image rates were right-skewed and correlated with their standard errors (*r* = 0.51), shares of images with positive and significant estimates are reported directly rather than derived from a normal random-effects distribution.

#### Half images

Each image was split in two ways: into two contiguous halves at the median tissue coordinate along the longer side, and into two halves interleaved as a 100-µm checkerboard. Distances were measured to all vessels of the whole image. Rates were fitted as above in halves containing at least 5 CD8^+^ T cells over at least three bins. Standard errors were inflated by the pooled Pearson dispersion of the half fits. Each half-image rate was modeled as the sum of an image effect, a within-image deviation and sampling error. The within-image variance was estimated by the Paule–Mandel method from half differences, and the image-level variance from half means. The share of true half-image variance common to both halves was given a patient-bootstrap interval (2,000 resamples).

### Held-out model comparison

Each METABRIC image was resampled to a 4-µm grid. Static models specify the density directly. In expK, the density is exp(*−d/λ*), multiplied by *K* in nests. Model expKD multiplies expK by exp(*−δ/µ*), where *δ* is depth into the nest. The transport models describe T cells that enter at vessel boundaries, move by random migration and are removed at a constant rate. In these models, a field *u* satisfies, in tissue,

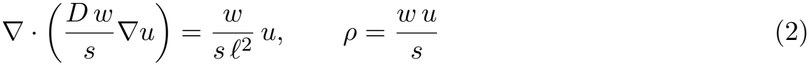

with *u* = 1 on vessel pixels and no flux at the tissue boundary. Here *s* is the relative migration speed (1 in stroma, *γ* in nests), *D* = *s*^2.7^ the relative diffusivity (the exponent is assumed), *w* a nest weight (*K* in nests, 1 in stroma), *ℓ* the penetration length in stroma, and *ρ* the density. The equation was solved with a cell-centered finite-volume scheme, using harmonic means of the coefficients at cell faces. T1 sets *γ* = *K* = 1, so nests are not barriers. T1D multiplies the T1 field by the expKD nest factor *K* exp(*−δ/µ*). T2a fits *ℓ*, *γ* and *K*, so its attenuation into nests (length *ℓγ*^1.35^) is tied to its stromal parameters.

Cell positions in an image were treated as draws from the density normalized over the likelihood domain, so only the shape of the density is fitted. Models were fitted by maximum likelihood (Nelder–Mead in log space). The model added in the final comparison, T1D, was fitted by an outer one-dimensional search over the length parameter with an inner Nelder–Mead search over the others, without initialization from previous solutions. Refitting expK and expKD in the same way changed their cross-validated totals by less than 0.3 nats. The primary comparison used five-fold cross-validation by patient, repeated five times. Each model was fitted on four folds and scored on the fifth. Totals were summed over patients and averaged over repetitions. Intervals used the corrected repeated *k*-fold *t* statistic with 24 degrees of freedom (Nadeau and Bengio 2003; Bouckaert and Frank 2004). The likelihood of T2a was also profiled over *γ* (0.002–2.5) on a 50/50 patient split (seed 2026).

#### Compartment decomposition

For an image with *n* cells at positions *x_k_*, density *r* over the domain *L*, and nest and stroma parts *N* and *S* with masses *Z*, *Z_N_* and *Z_S_*, the conditional log-likelihood decomposes as

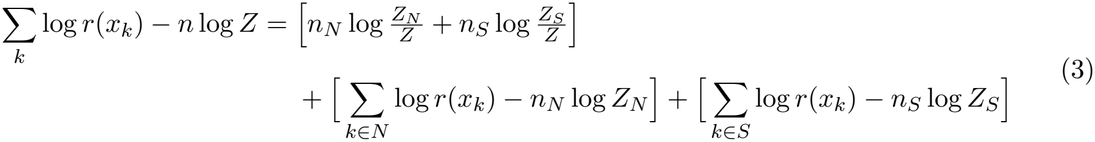

The three terms are membership, shape within nests and shape within stroma. Stroma was split again in the same way into stroma within 20 µm of a nest pixel and the rest. Differences between models decompose term by term. Each term was carried through the cross-validation and given the same corrected interval. The sum of the three terms reproduced the held-out log-likelihoods to within 0.01 nats for every model.

#### Grid resolution

In a separate check on a single patient split, every image was rebuilt at 2-µm and 1-µm spacing with the same domain and patient split. Models expK, expKD and T2a were then refitted. Held-out differences kept their sign (Supplementary Fig. S2).

#### Kernel comparison

For each held-out image of one 50/50 patient split (seed 2026), the T1D and expKD densities fitted on the other half were normalized over the likelihood domain. They were compared by the total-variation distance, which is half the summed absolute difference and equals the share of probability mass placed differently. This distance was computed over the domain and after renormalizing within stroma. The densities were also compared by the correlation of their logarithms over stromal pixels. The example image in Fig. 4a was selected by a predefined rule: the held-out image whose CD8^+^ count is closest to the median among images with at least 50 CD8^+^ T cells.

### Stromal profile by distance to nests

On the 4-µm grid, stromal pixels of the likelihood domain were binned by distance to the nearest nest pixel (*≤* 8, 8–20, 20–40, 40–80, 80–160 and *>* 160 µm) and by distance to the nearest vessel (edges 10, 20, 30, 40, 60, 80, 120, 160 and 240 µm). For each band, the observed number of CD8^+^ T cells was compared with the number expected if the image’s stromal CD8^+^ T cells were distributed in proportion to stromal area within each vessel-distance bin. Expectations from area alone, and from the fitted vessel kernel exp(*−d/λ*), were also computed. Observed and expected counts were summed over images before their ratio was taken. Near/far rate ratios were estimated by the Mantel–Haenszel estimator for person-time data (Mantel and Haenszel 1959; Greenland and Robins 1985), with strata defined by image or by image *×* vessel-distance bin. Intervals came from a patient bootstrap (10,000 resamples, seed 2027).

#### Profile across the nest boundary

The same within-image expectation from area, applied to the whole likelihood domain, was tabulated by signed distance to the nest boundary: depth into nests (distance to the nearest stromal pixel; *≤* 8, 8–16, 16–32 and *>* 32 µm) and distance into stroma (bands as above), with the same bootstrap. The nest-to-stroma density ratio is the ratio of the pooled observed-to-expected ratios of the two compartments.

### CAIX zone tests

Zones were tissue pixels within 15 µm of a seed cell. Seeds were CAIX^+^ cells that were neither immune nor vascular. In Basel and Zurich, these were non-T, CD45^−^, non-endothelial cells. In schwannoma, they were non-immune, non-vascular, non-erythrocyte cells. Models contained vessel distance (bins centered 15–105 µm), the zone indicator and their interaction, with core or region fixed effects, patient-clustered standard errors and *t*(*G −* 1) intervals. *G* was the number of patients with at least one T cell in the fitting window (236 in Basel, 71 in Zurich, 13 in schwannoma).

#### Self-seeding

If a fraction *f* of counted T cells are CAIX^+^ and may seed zones, and zones cover a fraction *π* of tissue, the zone rate ratio is inflated by (*f* + (1 *− f*)*π*)*/*(*π*(1 *− f*)) in the absence of a true effect. Seeding only from non-immune, non-vascular cells removes this term.

#### Permutation design

In each core or region, the CAIX labels of eligible seed cells were permuted within strata of cell class *×* 10-µm bin of the cell’s own vessel distance (last bin *≥* 150 µm). Classes were panCK^+^ or panCK^−^ in the breast cohorts and population labels in schwannoma. Each pseudo-zone therefore has the same number of seeds, of the same classes, at the same vessel distances as the real zone. The zone model was refitted for each of 200 permutations (seed 2029). The adjusted log rate ratio is the observed log rate ratio minus the mean permuted log rate ratio. Its standard error is the patient-clustered standard error of the observed estimate, with a *t*(*G −* 1) reference. The change in decay rate inside zones was adjusted in the same way. In secondary analyses, a second permutation also stratified by a neighborhood bin. Covariate models added composition: the panCK^+^ share or the published tumor-mask share in the breast cohorts, and the Schwann-cell share, alone or with the myeloid share, in schwannoma. Cohort estimates were pooled by random effects with the DerSimonian–Laird variance and the modified Hartung–Knapp–Sidik–Jonkman interval (Röver et al. 2015), after inflating each standard error by *t*(0.975*, G −* 1)*/*1.96. Fixed-effect estimates are also reported.

### Synthetic data

The synthetic cohorts in Figs. 3a and 5b test whether an estimator recovers known ground truth under conditions resembling those of the real data. Each was analyzed with the same code as the real data.

#### Composition cohorts (**Fig 3a**)

Each of 20 cohorts had 300 images, one per patient. Each image had 10-µm vessel-distance bins of tissue area 20,000 µm^2^ *× U* (0.8, 1.2). The stromal share of tissue fell with distance as *s*(*d*) = *s_i_* exp(*−d/L_i_*), with *s_i_ ∼ U* (0.5, 0.9) and *L_i_ ∼ U* (80, 200) µm, clipped to [0.05, 0.95]. The remainder was nest, covered entirely by the epithelial mask. Cell counts were Poisson. Resident stromal cells and macrophages had densities of 1,500 and 200 per mm^2^ of stroma, and epithelial cells 3,500 per mm^2^ of nest. CD8^+^ T cells had density *c_i_* exp(*−κd*) per mm^2^ of stroma, with *c_i_ ∼ U* (100, 400) per mm^2^ and *κ* = 2 per mm, and 3.5% of that density in nests. The models were fitted as for METABRIC.

#### Zone data sets (**Fig. 5b**)

Twenty data sets were generated in the file formats of the published breast and schwannoma data and analyzed with the same zone-test code. In the breast format (two cohorts of 30 cores of 200 *×* 200 µm, two cores per patient, approximately 900 cells per core, generated by Voronoi tessellation), tumor was the union of three disks of radius 40 µm. T cells made up 3% of cells in tumor and 12% in stroma, and endothelial cells 4%. CAIX was high in a random 12% of tumor cells and 5% of T cells. In the schwannoma format (20 regions, two per patient), populations were mixed in the proportions of the published data, and CD8^+^ T cells were placed at random. CAIX was high in 15% of Schwann cells and 5% of CD8^+^ T cells. CAIX had no effect on T-cell positions in any data set.

## Data availability

All data analyzed here are publicly available. METABRIC imaging mass cytometry: Zenodo 10.5281/zenodo.5850952 (single-cell data and masks), 10.5281/zenodo.15615709 (corrected cell masks) and 10.5281/zenodo.6036188 (image stacks). Basel and Zurich cohorts: Zenodo 10.5281/zenodo.3518284. NF2-related vestibular schwannoma: Dryad 10.5061/dryad.wwpzgmstv. Three-dimensional imaging mass cytometry: Zenodo 10.5281/zenodo.4752030.

## Supplementary Information

### Supplementary Methods

#### Oxygen and glucose in a Krogh cord (Supplementary Fig. S1)

Tissue around a vessel was modeled as a Krogh cylinder (Krogh 1919): a capillary of radius 5 µm in a cord of radius 105 µm, the mean cord radius measured in a murine tumor (Hirst et al. 1991). With *u* = *p*_O2_ */p*_0_ and *v* = *c_g_/c_g_*_0_, the concentrations relative to their capillary values, steady radial diffusion with Michaelis–Menten consumption gives

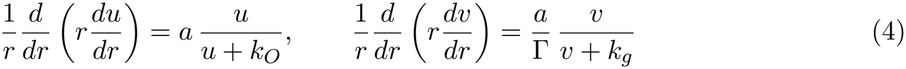

with *u* = *v* = 1 at the capillary wall and no flux at the cord edge. The constant *a* = *M_O_/*(*D_O_ p*_0_) was calibrated so that, with zero-order consumption, oxygen would just reach zero at the cord edge (*p*_0_ = 40 mmHg, *D_O_* = 2,000 µm^2^ s^−1^). This gives *M_O_ ≈* 5.7 mmHg s^−1^, of the same order as consumption measured in multicellular spheroids (Mueller-Klieser et al. 1986). The half-saturation constants, *k_O_* = 1 mmHg*/p*_0_ and *k_g_* = 0.02 (approximately 0.15 mM, compared with 8 mM plasma glucose), are assumed. The equations were solved by finite volumes with Newton iteration.

The supply ratio

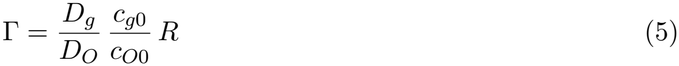

compares the supply of glucose and oxygen relative to their consumption. Here *R* is the molar ratio of oxygen to glucose uptake. Glucose is depleted substantially within the cord only as Γ approaches 1. Each factor was taken from measurements. *R* came from oxygen and glucose uptake measured in the same tissue-isolated xenografts (16 lines; median 1.66, interquartile range 1.27–1.94, range 0.72–2.54; Kallinowski et al. 1989). In human gliomas measured by PET, *R* is 1.25–1.93, with the lower value obtained after the lumped-constant correction that the authors discuss (Rhodes et al. 1983). Glucose diffusivity was that measured in intact tumor slices (2.6 *×* 10^−6^ cm^2^ s^−1^) and, as a lower bound, in packed tumor cells (4.3 *×* 10^−7^ cm^2^ s^−1^; Busemeyer et al. 1977). Oxygen diffusivity in tumor tissue (Grote et al. 1977), or at matched water content (Vaupel and Piazena 2023), gave *D_g_/D_O_* = 0.125–0.149 for slices and 0.025–0.026 for packed cells. The capillary concentration ratio, *c_g_*_0_*/c_O_*_0_ = 79–136, came from arterial and tumor-venous glucose and *p*_O2_ measured in the same xenograft system (Kallinowski et al. 1988; Vaupel et al. 1987). Venous values were corrected for 23% arteriovenous shunting (Vaupel et al. 1989) using an assumed oxygen dissociation curve. Tissue oxygen solubility was taken from Grote et al. (1977).

With intact-tissue diffusivity, Γ was 12.5–39 for the interquartile range of *R* (7.0–51 over its full range; 12.3–39 for the glioma values). Oxygen fell to 0.13 of its capillary value at the cord edge (cord average 0.21), whereas cord-averaged glucose stayed at 0.93–0.98 (0.87–0.98 over the full range of *R*). With packed-cell diffusivity, Γ was 2.5–6.8, and cord-averaged glucose was 0.64–0.87 (Γ 1.4–8.9 and glucose 0.38–0.90 over the full range of *R*). *R* was measured on whole tumors, so it already includes any extra glucose uptake by hypoxic cells. We also tripled glucose consumption below 10 mmHg (78% of the cord’s area) and re-solved the normoxic consumption ratio so that the cord-averaged uptake ratio still equaled the measured *R*. Cord-averaged glucose then changed by at most 0.02. Tripling hypoxic consumption without that constraint would imply 2.3–2.6 times the measured glucose uptake per unit of oxygen uptake, which is inconsistent with the measurements. These are averages over oxygen-supplied tissue. Interstitial glucose pooled from whole murine pancreatic tumors is about 40% of the plasma level (Sullivan et al. 2019), lower than the cord predicts. Tissue beyond the oxygen penetration depth, where glycolysis continues, may account for the difference. The calculation rests on a single measurement of glucose diffusivity in tumor tissue, and this is its largest uncertainty.

---

**Figure S1:**
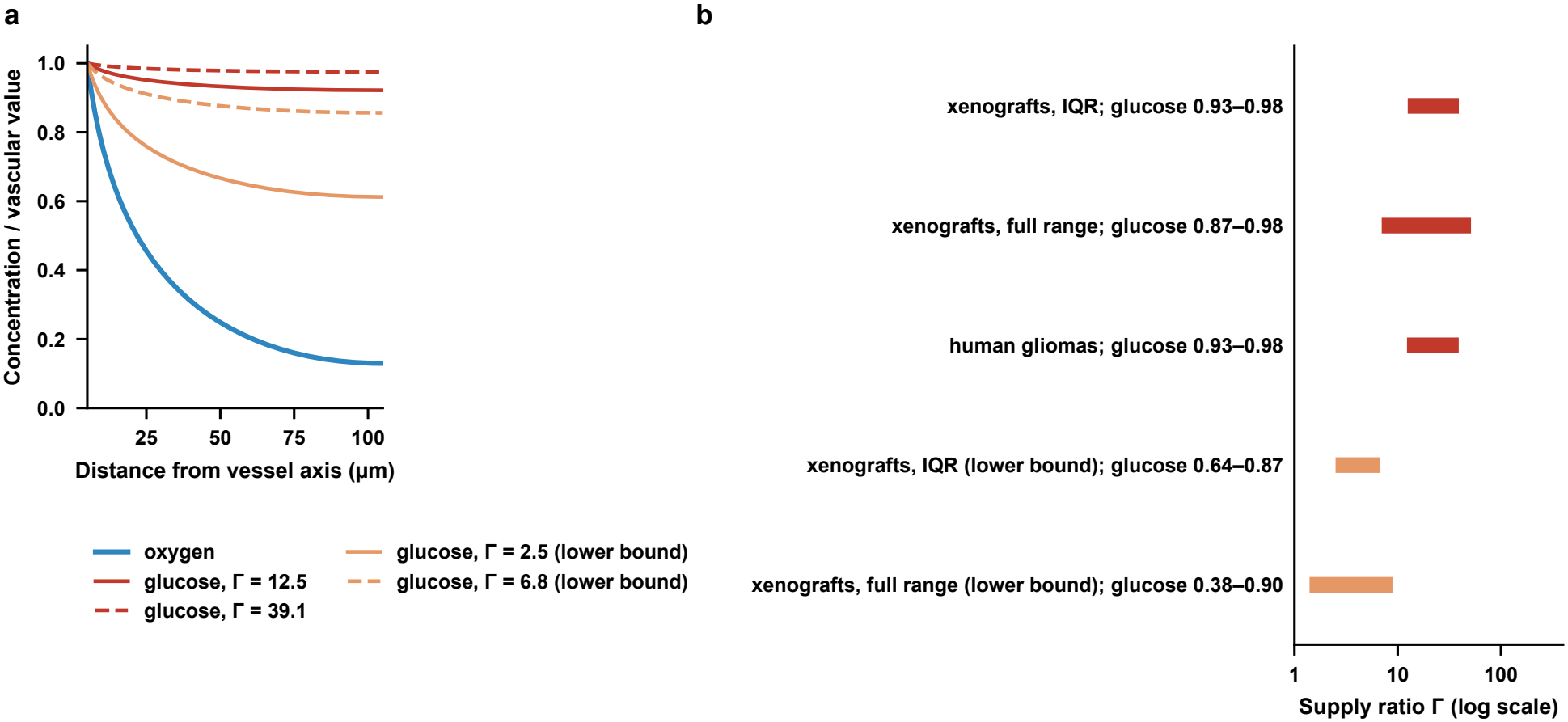
Oxygen is depleted before glucose within perfused tissue cords. **a**, Radial profiles in a Krogh tissue cylinder of radius 105 µm with Michaelis–Menten consumption: oxygen, and glucose at the ends of the central (interquartile) and lower-bound ranges of the supply ratio Γ. **b**, Ranges of Γ for each set of inputs, labeled with the cord-averaged glucose as a fraction of its vascular value (Supplementary Methods).

**Figure S2:**
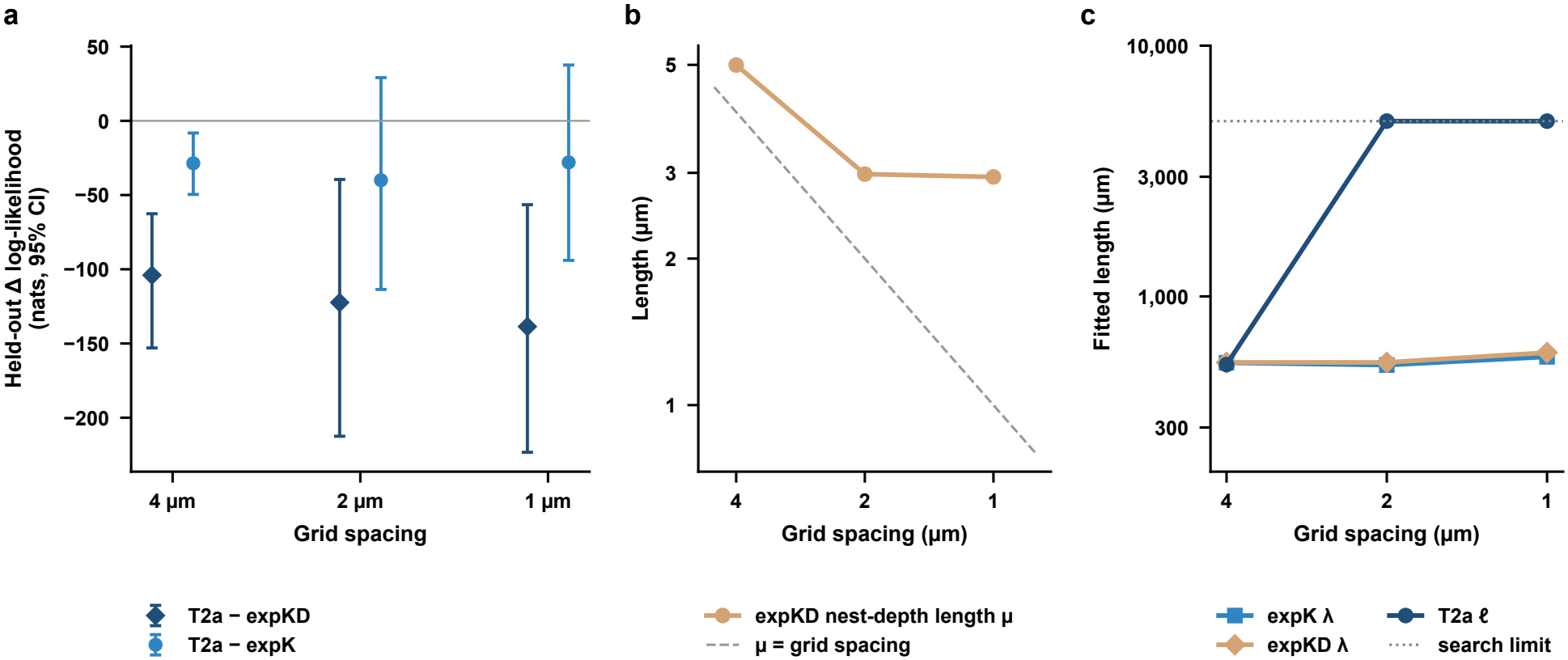
The held-out comparison on finer grids. Endothelium-supported vessels; one 50/50 patient split (seed 2026). **a**, T2a − expKD and T2a − expK at grid spacings of 4, 2 and 1 µm (nats; patient-bootstrap 95% CI). **b**, expKD nest-depth length *µ* against grid spacing; dashed line, *µ* equal to the grid spacing. **c**, Fitted length parameters (expK *λ*, expKD *λ*, T2a *ℓ*); dotted line, the 5,000-µm search limit.

**Figure S3:**
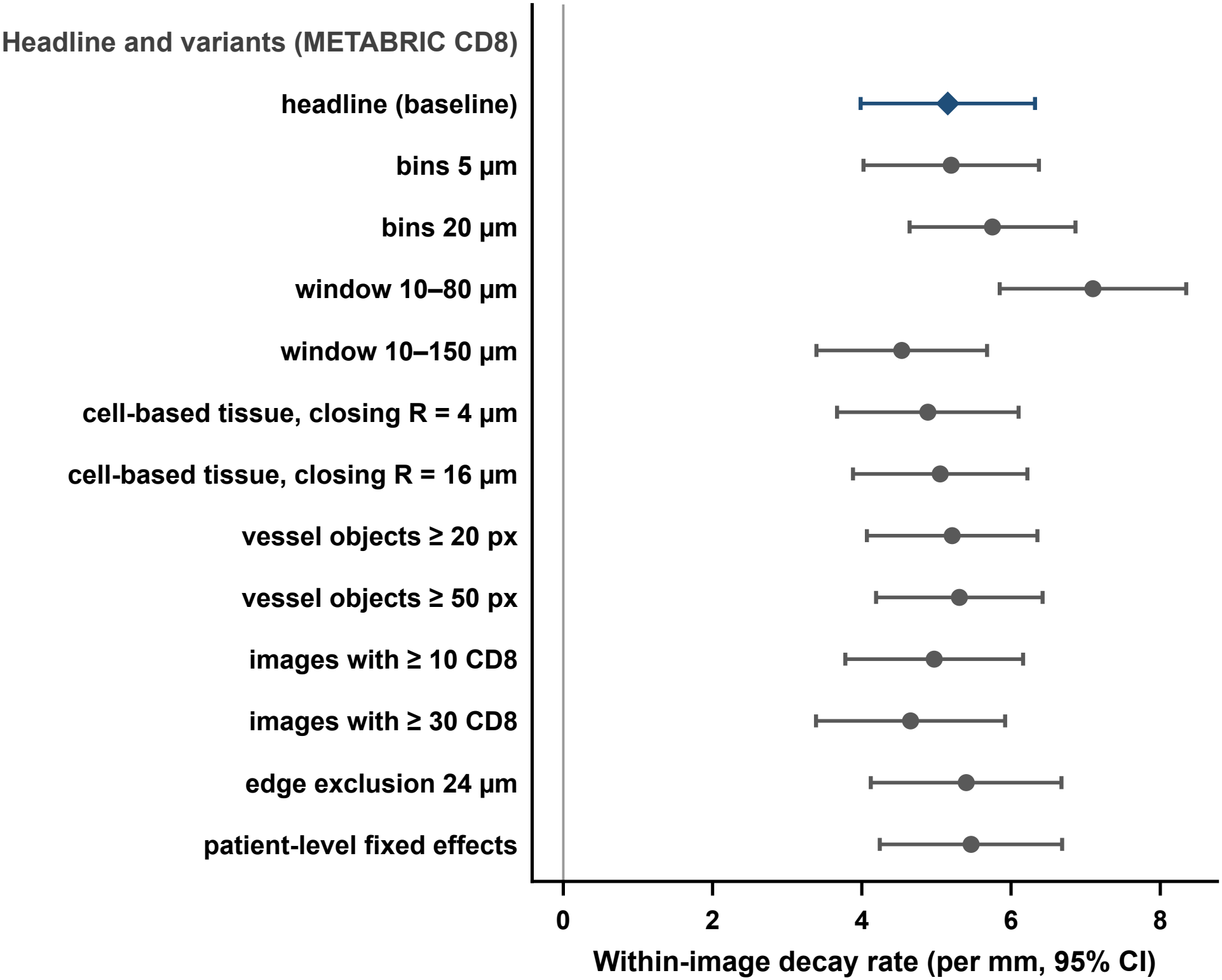
Robustness of the METABRIC CD8^+^ decay rate. The main estimate and 12 variants, each changing one analysis choice (Methods); patient-clustered 95% CI.

